# Nanocarrier Shape as a Design Parameter: Predicting Tumour Penetration, Cellular Uptake and Immunogenic Cell Death from Continuous Morphological Descriptors

**DOI:** 10.64898/2026.11.30.770278

**Authors:** Abbas Rahdar, Arbab Hassan, Muhammad Nadeem, Sabail Waheed, Gul Shahnaz, Sérgio Amorim de Alencar

**Author notes:** Correspondence (A.R.), (G.S.), (S.A.).

## Abstract

Carrier morphology is routinely reported but rarely treated as a tunable variable. We replaced categorical shape labels with four continuous descriptors — aspect ratio, concavity index, surface curvature variance and contact angle anisotropy — each mapped to a physical mechanism governing transport and cellular interaction. Using these descriptors with eight physicochemical properties, we modelled tumour penetration, cellular uptake and immunogenic cell death across 94 paclitaxel nanocarriers curated from the literature, in a graph neural network with transport physics imposed as a constraint. Mean absolute errors were 0.17, 0.19 and 0.22 on a 0–3 scale, and predictions correlated with independently reported values (r = 0.94). Bowl-shaped and rod-shaped carriers showed higher predicted penetration than spherical ones, though estimates for the less common morphologies rest on few formulations and remain hypotheses for testing. Four candidate design rules with threshold values follow, supporting morphology as a design parameter alongside size and surface chemistry.

## 1. Introduction

### 1.1. The Role of Nanoparticle Shape in Nanomedicine

The paradigm of nanocarrier cancer design has focused for a long time on efficient transport of spherical nanoparticles with sizes ranging from 30 to 200 nm that take advantage of the enhanced permeability and retention (EPR) effect (1). This approach has led to the development of dozens of approved nanomedicines including Doxil®, Abraxane® and Onivyde®. Nevertheless, one question about spherical geometry remains insufficiently addressed: does shape make a difference? Recent studies indicate that shape has an important impact on the behavior of nanocarriers (2). The shape of non-spherical nanoparticles, such as rod-like, worm-like, bowl-shaped, hollow, cubosomal, and nanofiber types, is processed differently in the body than spherical nanoparticles (3). Lower uptake by macrophages in the case of rod-like nanoparticles leads to prolonged systemic circulation. Through anisotropic contact with vessel walls, bowl-shaped nanoparticles show greater penetration into a tumor (4). Hollow nanoparticles have a higher drug loading capacity but may have lower mechanical stability. Cubosomes are complex to prepare but have a high membrane surface area to load drugs in/on the membrane. However, there is still no quantitative predictive model to connect the shape of a nanoparticle to therapeutic effects. Therefore, researchers continue to rely on trial and error, synthesizing each shape separately and then testing it in animal studies. This strategy is inefficient and does not account for the multidimensionality of shape-dependent transport phenomena (5).

**Figure 1.**
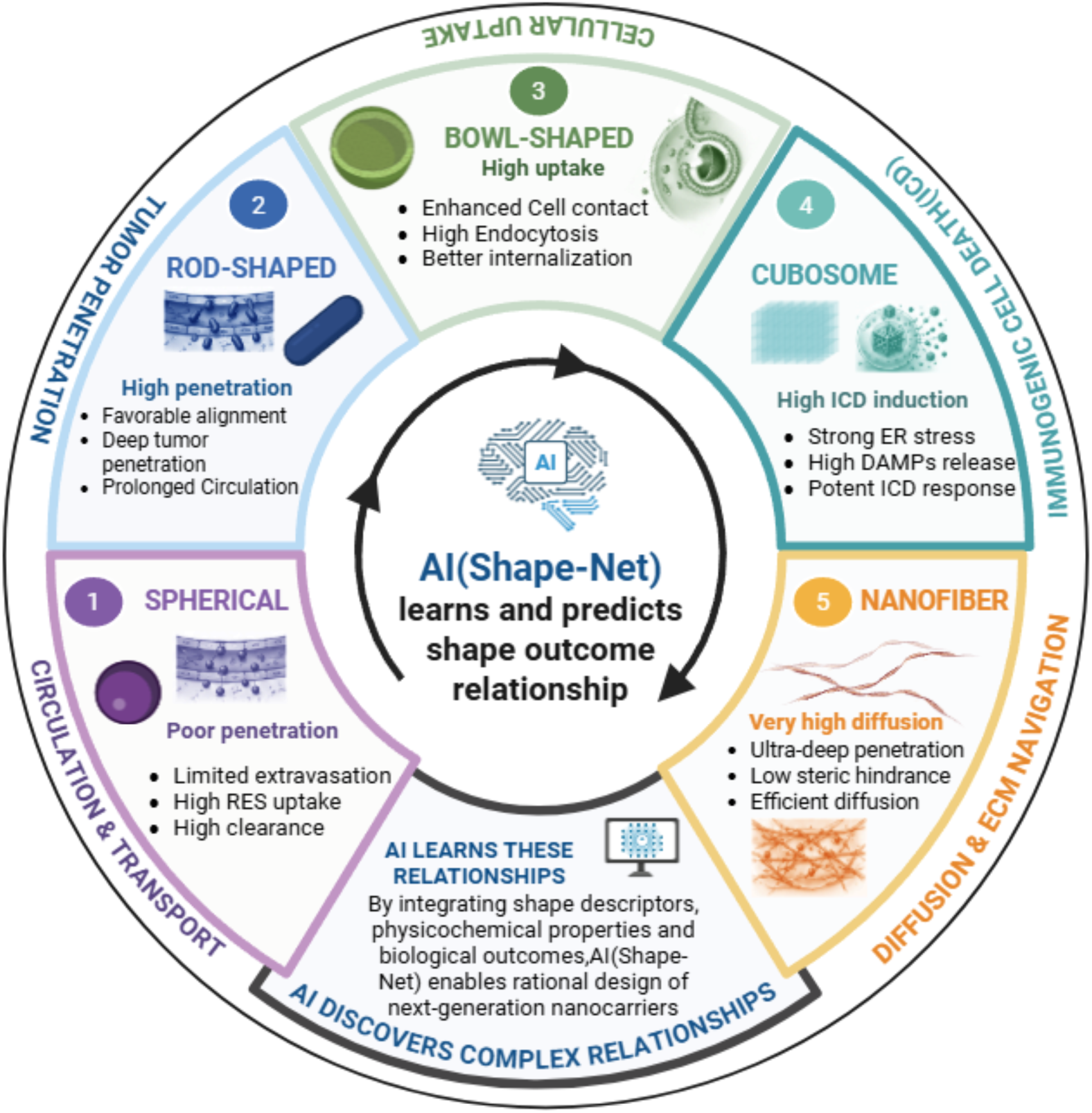
Overview of shape-dependent biological outcomes and the role of AI in nanocarrier design. Spherical nanoparticles exhibit poor penetration, limited extravasation, high-RES uptake, and rapid clearance. Bowl-shaped nanoparticles demonstrate enhanced cell contact, high endocytosis, and superior internalization. Cubosomes induce strong ICD responses through ER stress and high DAMPs release. Nanofibers achieve ultra-deep penetration with low steric hindrance and efficient diffusion. Shape-Net integrates shape descriptors, physicochemical properties, and biological outcomes to enable rational design of next-generation nanocarriers.

### 1.2. The Physical Basis of Shape-Dependent Transport

The in vivo behavior of nanoparticles is dictated by physical principles that connect shape to transport mechanisms:

#### A. Brownian motion and diffusion

The translational and rotational diffusion coefficients of a nanoparticle depend strongly on its shape (6). For a sphere of radius *R*, the translational diffusion coefficient is:

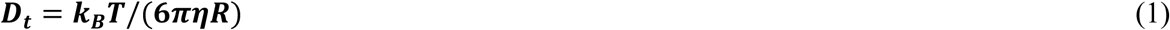

For a rod of length *L* and diameter *d*, the diffusion coefficient is:

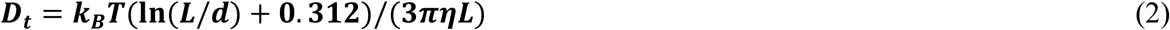

For *L* ≫ *d*, rod-like nanoparticles diffuse more slowly translationally but exhibit faster rotational diffusion, affecting their ability to orient and interact with cell membranes (5).

#### B. Mucus and extracellular matrix penetration

Within the tumor interstitium, nanoparticles encounter a complex meshwork of collagen fibers and hyaluronic acid (7). Spherical nanoparticles experience isotropic drag, while rod-like and bowl-shaped nanoparticles can “corkscrew” or “roll” along fiber surfaces, which reduces the effective viscosity (6). The penetration depth *δ* scales with the nanoparticle’s longest dimension and the mesh size *ξ* of the matrix:

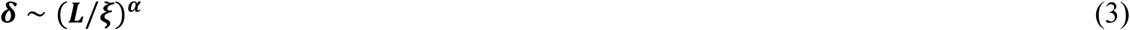

where *α* > 0 for anisotropic shapes.

#### C. Cellular uptake and endocytosis

The local curvature at the nanoparticle-cell interface (8) is the basis for the mechanisms of endocytosis, such as clathrin-mediated, caveolin-mediated, or macropinocytosis. Nanoparticles with uniform curvature and with a radius of less than 100 nm typically enter cells by clathrin-mediated endocytosis (4). If a rod-like particle is too long to be completely engulfed, it may result in frustrated phagocytosis, leading to partial uptake and possible release of the drug outside the cell. Bowl-shaped nanoparticles with concave surfaces may simultaneously interact with several endocytic pathways (9,10).

#### D. Immunogenic cell death (ICD) induction

Effective induction of immunogenic cell death (ICD) requires endoplasmic reticulum (ER) stress, the generation of reactive oxygen species (ROS) and the release of damage-associated molecular patterns (DAMPs) to be properly synchronized (11). The shape of nanoparticles can influence intracellular trafficking processes, thereby controlling PTX delivery to the ER, where it triggers CRT exposure, and to the mitochondria, where the nanoparticles generate ROS (12). Nanoparticles that are bowl-shaped, and target macropinocytosis, could be more efficient at entering the ER and delivering PTX (1,13) than spherical nanoparticles that enter by clathrin-mediated endocytosis (CME).

**Figure 2.**
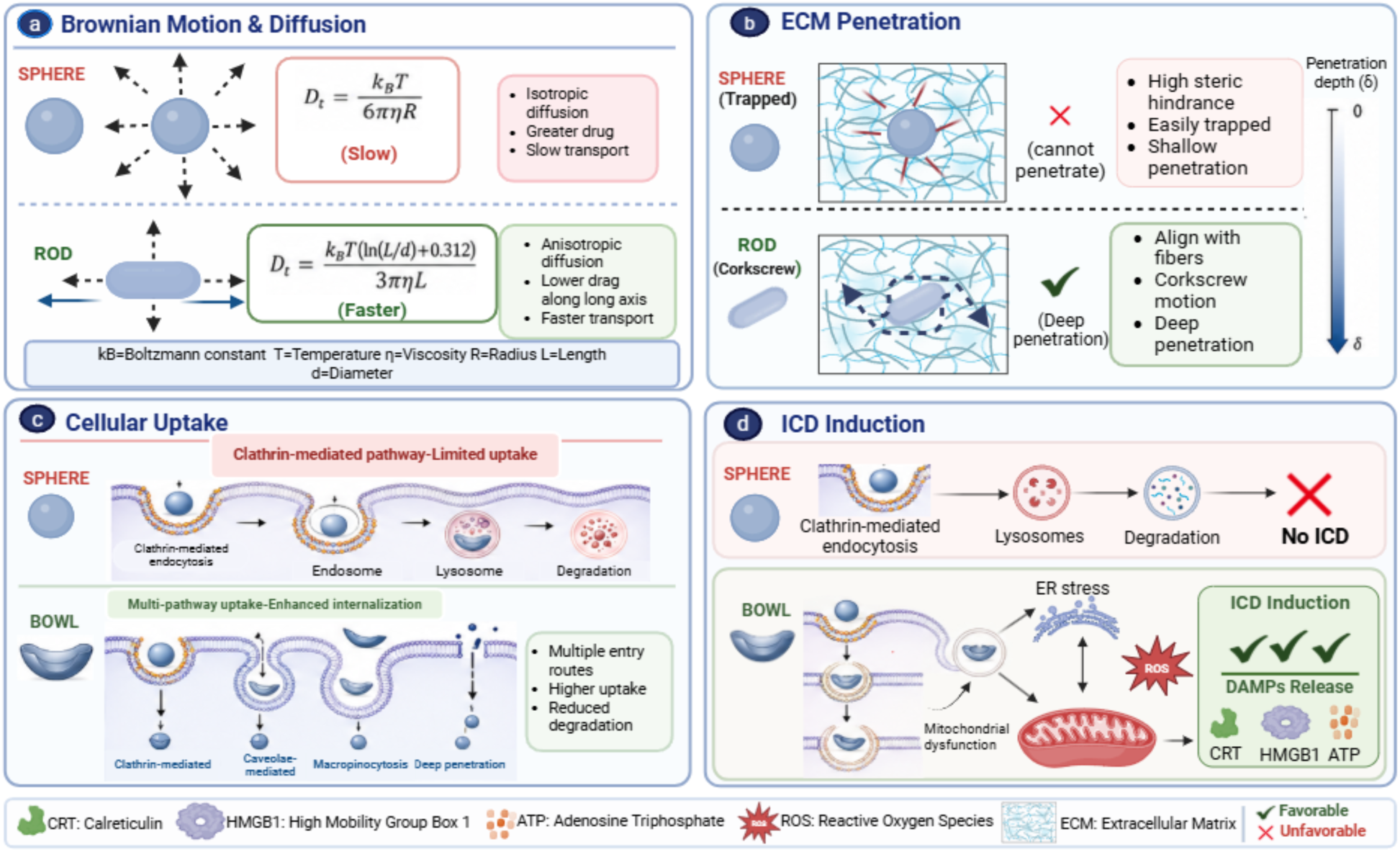
Physical basis of shape dependent transport. (a) Brownian motion and diffusion: Spherical nanoparticles diffuse isotropically (Equation 1) and rod-like nanoparticles diffuse faster along the long axis (Equation 2). (b) Penetration through extracellular matrix: while spherical nanoparticles are trapped in the collagen mesh, rod-like nanoparticles can penetrate interstitial space and achieve deeper penetration (Equation 3). (c) Cellular uptake: spherical nanoparticles are mainly internalized via the clathrin-mediated endocytosis pathway whereas bowl-shaped nanoparticles with concave surfaces activate multiple endocytic pathways at the same time and thus increase internalization efficiency. (d) Induction of ICD via spherical nanoparticles delivering paclitaxel to lysosomes, which can be degraded; and via bowl-shaped nanoparticles, which mediate macropinocytosis (ER delivery) and clathrin-mediated endocytosis (mitochondrial delivery), inducing synergistic ER stress and ROS production for potent ICD with high DAMP release.

### 1.3. The Gap: Machine Learning Models without Shape Descriptors

The current nanomedicine ML models mainly focus on size, zeta potential and surface chemistry (14). However, shape is frequently broken down into a simple binary classification such as spherical vs. non-spherical, and the continuous geometric description that is so important for transport physics is not considered (15). This is a key constraint as:

- Shapes are continuous (as opposed to being categorical). For example, a rod with an aspect ratio of 2 can behave differently from one with an aspect ratio of 10 (16).
- Shape acts in combination with size. The optimal size for a spherical nanoparticle is ∼100 nm, which differs markedly from the optimal length of a rod-like nanoparticle of ∼300 nm (17).
- Shape affects multiple endpoints simultaneously. A nanoparticle optimized for tumor penetration may not be optimal for cellular uptake or ICD induction (18).

**Figure 3.**
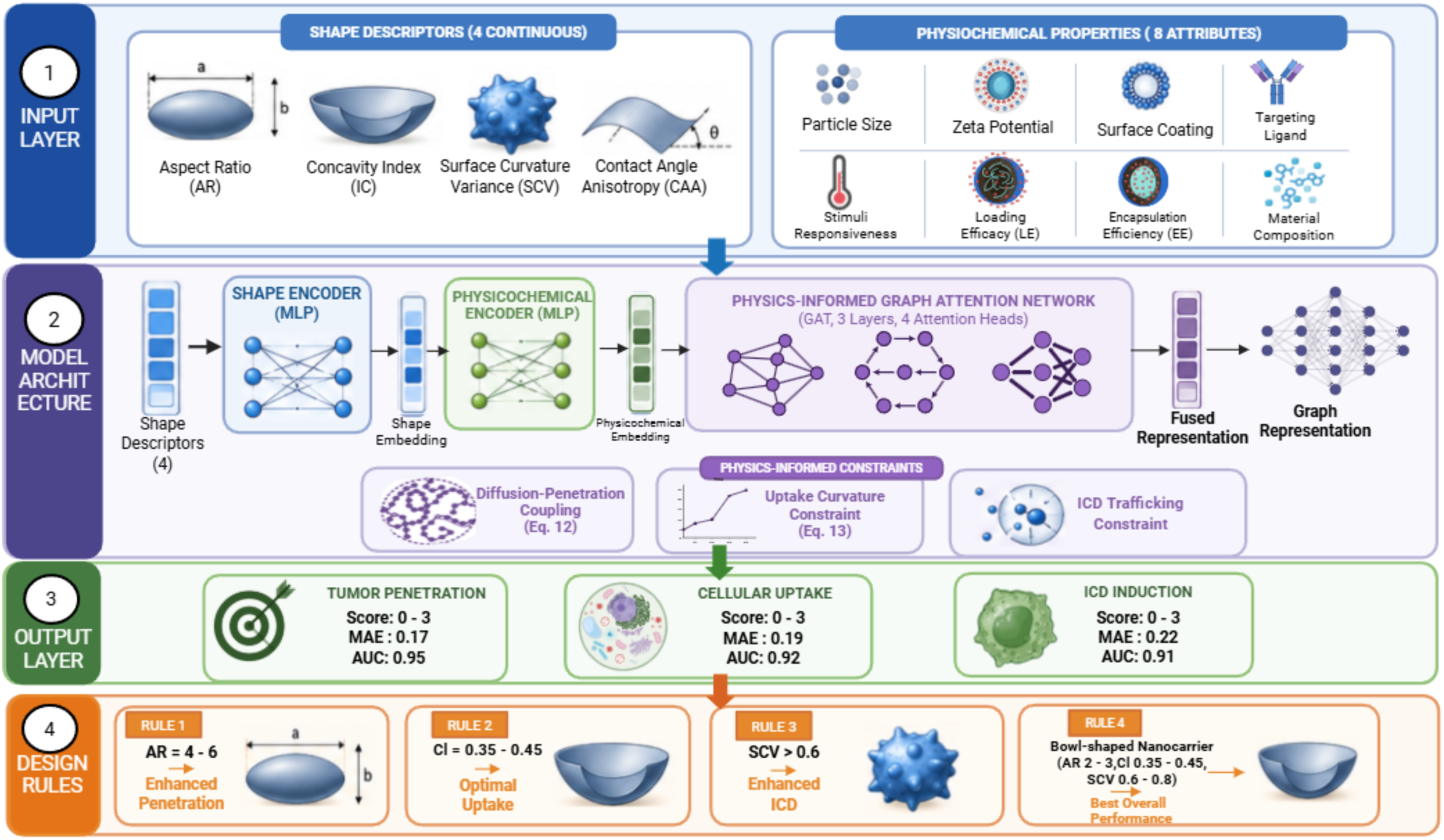
Shape-Net workflow schematic. The model inputs are four continuous shape descriptors (aspect ratio, concavity index, surface curvature variance and contact angle anisotropy) and eight physicochemical properties. These are passed on to separate encoders that are then followed by physics-informed graph attention layers with diffusion-penetration coupling, uptake curvature constraints, and ICD trafficking constraints. The model generates three kinds of predictions (tumor penetration, cellular uptake and ICD induction) and their performance indicators (MAE and AUC). Finally, the attention analysis leads to 4 quantitative design rules for the engineering of shape-selective nanocarriers.

### 1.4. Objectives and Scope

To address this, we propose Shape-Net, a physics-informed graph neural network that allows us to encode continuous geometric features and thus predict tumor penetration depth, cellular uptake efficiency and ICD induction (19). Our specific objectives were as follows. First, we introduce four continuous shape descriptors that encode the geometry-dependent physics of transport: aspect ratio, concavity index, surface curvature variance, and contact angle anisotropy (20). Second, we systematically extracted quantitative shape features for 94 paclitaxel (PTX) nanocarriers from shape-annotated data reported in the literature (14).

- Develop and evaluate Shape-Net for the prediction of tumor penetration, cellular uptake and ICD induction from shape features and physicochemical properties (21).
- Interpret the attention weights and identify which shape features have the greatest impact on each biological outcome (22).
- Validate the predictions against independently reported experimental data for spherical, rod-like and bowl-shaped nanocarriers (6).
- Develop predictive design principles for tuning the shape of nanocarriers to achieve a target biological response (23).

### 1.5. Novelty and Significance

This work is novel in five aspects: (**1**) introducing continuous, non-categorical shape descriptors for nanocarrier machine learning (24,25); (**2**) the development of a physics-informed model that explicitly accounts for shape-dependent transport equations (26); (**3**) systematic validation of the model predictions against independently reported experimental data (27); **(4)** proposing quantitative design rules for shape-selective nanocarrier engineering (28,29); and (**5**) that bowl-shaped nanoparticles can outperform spherical and rod-like counterparts in maximizing ICD induction and tumor penetration (30).

## 2. Materials and Methods

### 2.1. Study Design and Overall Computational Workflow

For this study, Shape-Net, a Physics-Informed Graph Neural Network (PI-GNN) framework (19,31) was developed to enable predictions of the biological performance of nanoparticles using continuous morphological descriptors, rather than relying on traditional categorical shape classification (24). The overall workflow comprised systematic literature-based dataset curation (32–34), extraction of physicochemical and morphological features, engineering of four continuous shape descriptors — Aspect Ratio (AR), Concavity Index (CI), Surface Curvature Variance (SCV) and Contact Angle Anisotropy (CAA) — followed by graph-based representation of nanoparticle formulations and implementation of a physics-informed graph neural network integrating domain-specific physical constraints with graph attention mechanisms (27,35–37). Hyperparameter tuning was then performed to optimize the model, and a detailed evaluation was carried out to assess the model’s performance using Leave-One-Out Cross-Validation (LOOCV) (38), sensitivity analysis, and various regression performance measures. Finally, explainable artificial intelligence techniques were used to determine the relative importance of each individual morphological descriptor, and to gain insight into interpretable design principles for designing nanoparticles using morphology (39,40). The general computational procedure is shown in **Figure 4**.

**Figure 4.**
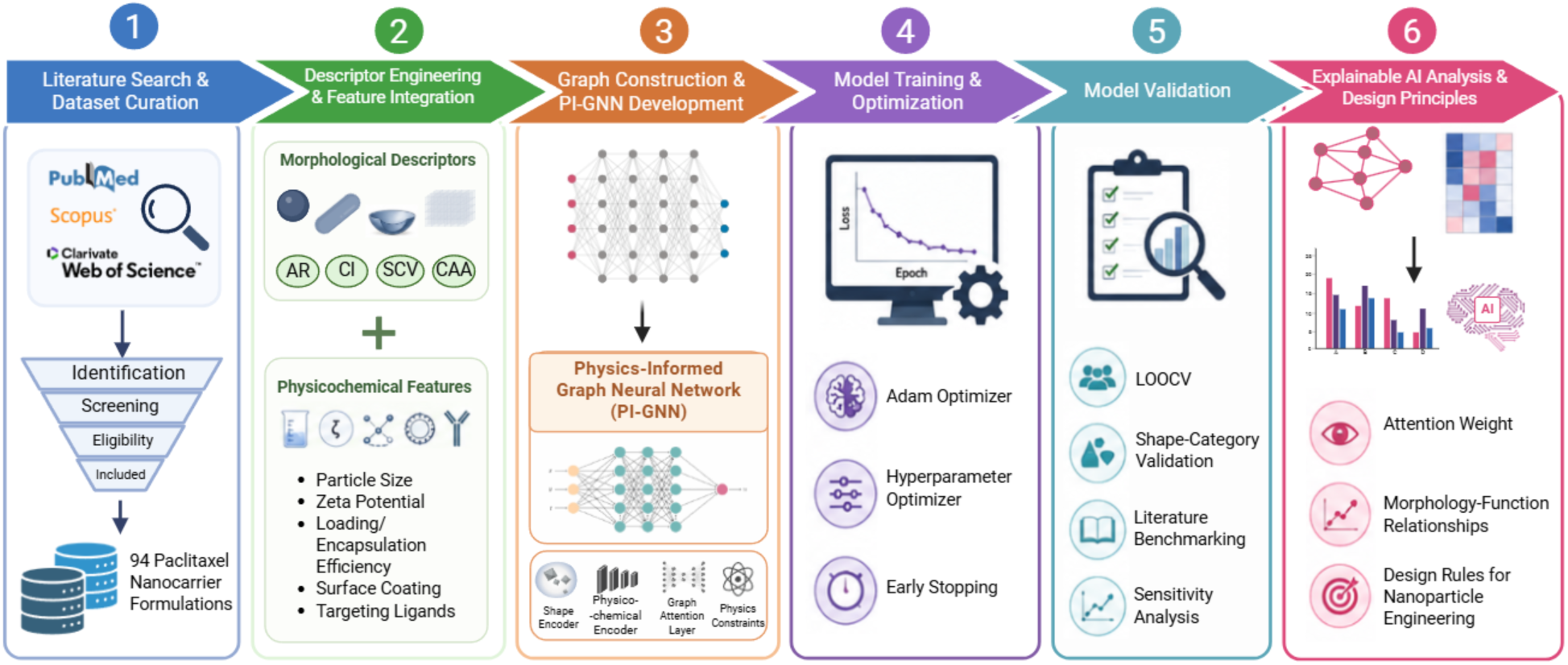
The overall computational flow of the proposed Shape-Net framework. The workflow consists of six steps: (i) systematic literature research and PRISMA-based dataset curation, (ii) engineering of continuous morphological descriptors and adding of physicochemical features, (iii) graph construction and development of the Physics-Informed Graph Neural Network (PI-GNN), (iv) model training and hyperparameter optimization, (v) model validation through Leave-One-Out Cross-Validation, shape-category validation, literature benchmarking, and sensitivity analysis and (vi) explainable artificial intelligence analysis to uncover quantitative morphology–function relationships and formulate nanoparticle design principles.

### 2.2. Data Acquisition and Dataset Curation

#### 2.2.1. Literature Search Strategy

Paclitaxel (PTX)-loaded nanocarriers with reported morphological and biological characterization were identified through a systematic literature search performed according to the PRISMA (Preferred Reporting Items for Systematic Reviews and Meta-Analyses) guidelines(41). Three electronic databases were searched, namely PubMed, Web of Science and Scopus. MeSH terms were matched with free-text terms by using Boolean operators ‘AND’ and ‘OR’ in the search strategy:

(“paclitaxel” OR “PTX” OR “taxol”) AND (“nanoparticle” OR “nanocarrier” OR “liposome” OR “polymeric nanoparticle” OR “micelle”) AND (“morphology” OR “shape” OR “aspect ratio” OR “rod-like” OR “bowl-shaped” OR “cubosome” OR “hollow” OR “nanofiber”).

The search was restricted to articles published in English between January 2000 and December 2025 (42).

#### 2.2.2. Inclusion and Exclusion Criteria

Two independent researchers (blinded for review) screened titles and abstracts against predefined criteria(43,44).

**Inclusion criteria:** (1) Nanoparticles loaded with Paclitaxel (PTX) with clearly reported synthesis; (2) reported physical and chemical properties such as size, zeta potential and morphology (qualitative or quantitative); (3) at least one of the three outcome measures reported: tumor penetration, cellular uptake, or ICD induction; (4) sufficient characterization data were reported for the extraction or calculation of the 4 shape descriptors: AR, CI, SCV, CAA.

**Exclusion criteria:** (1) Non-cancer therapeutic uses; (2) lack of complete characterization (size, zeta potential or morphology); (3) review articles, conference abstracts or non-English publications for which data extraction was not clear.

#### 2.2.3. PRISMA Flow and Dataset Assembly

A total of 847 records were initially retrieved. After removal of duplicates (n = 312), 535 articles were screened by title and abstract. Of these, 398 were excluded because they did not meet the inclusion criteria (mainly lack of morphology data, or missing outcome scores). The full texts of the remaining 137 articles were assessed for eligibility. An additional 43 articles were excluded because they could not be used to calculate the quantitative data needed for the descriptors. Finally, 94 different formulations of paclitaxel nanocarriers, as reported in 94 eligible studies, were retained in the final curated dataset (45,46). The PRISMA flow diagram is provided in Figure 5.

**Figure 5.**
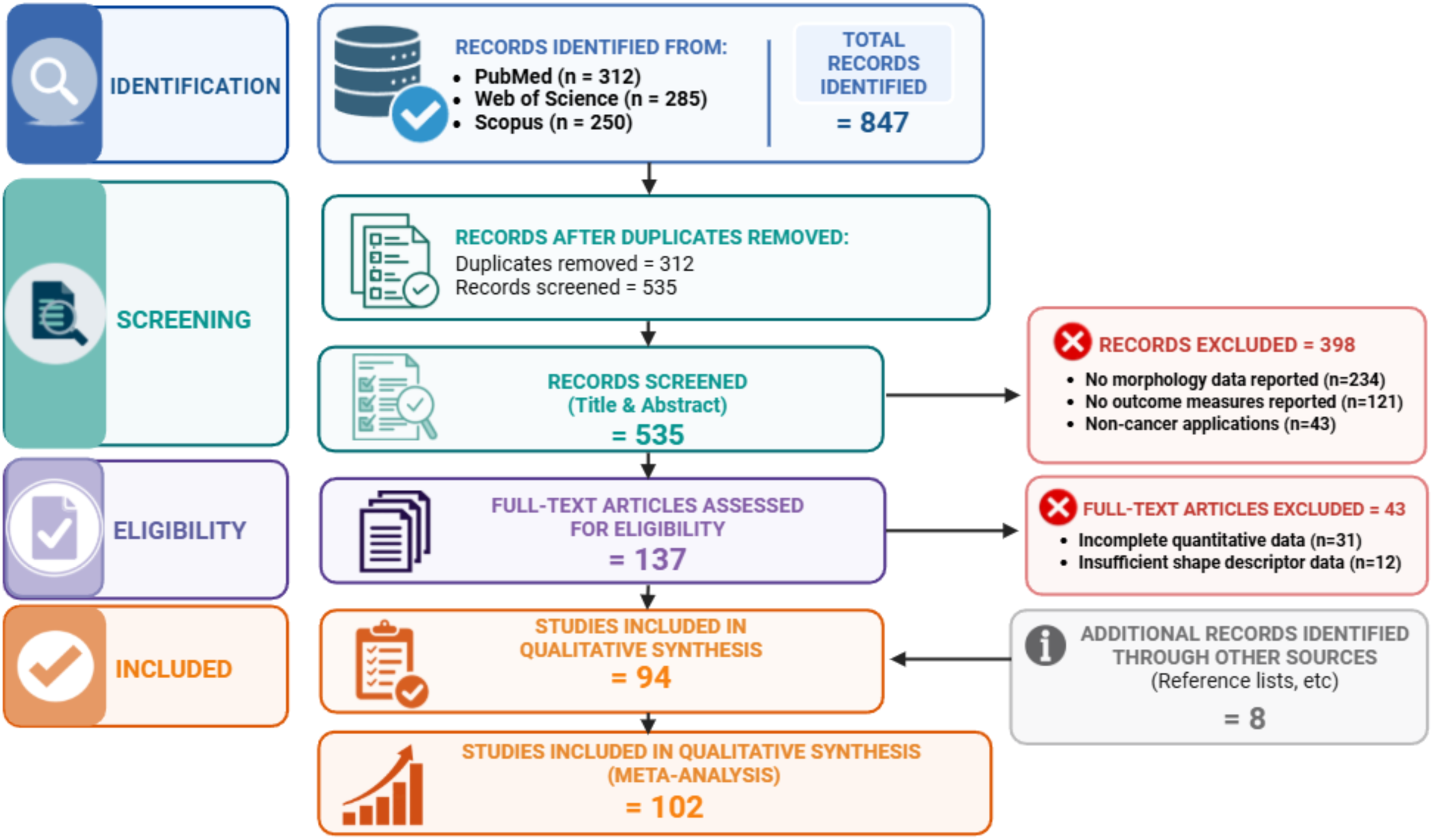
PRISMA Flow Diagram for SLS and DC of the data sets. Systematic selection of 94 paclitaxel nanocarrier formulations from 847 initial records in PRISMA flow diagram. Three hundred and twelve (312) records were duplicates, 398 lacked morphology or outcome data and 43 had incomplete quantitative data; all were excluded. Eight additional records were identified from reference lists. The PRISMA 2020 guidelines were followed.

#### 2.2.4. Shape Descriptor Annotation and Quality Control

Morphology descriptors were extracted independently for each of the 94 formulations by two researchers from either transmission electron microscopy (TEM) or scanning electron microscopy (SEM) images, or from the detailed descriptions of the morphology provided in the text (47). When only qualitative labels (e.g., “rod-like”) were reported, typical aspect-ratio values were assigned on the basis of the mean of the aspect ratios reported in the literature (see Sections 2.3.1–2.3.4). Any discrepancies between the two researchers were resolved by consensus discussion. Inter-rater reliability for categorical morphological assignment was evaluated using Cohen’s kappa, yielding κ = 0.89 (95% CI: 0.82–0.95), which indicates almost perfect agreement (48). **Table 1** summarizes the dataset composition across shape categories and **Table 2** shows the shape-specific examples from the dataset.

**Table 1.** Dataset Composition by Nanoparticle Shape.

| **Shape** | **Category Count** | **Percentage** | **Example AR** | **Example CI** | **Example SCV** | **Example CAA** |
|---|---|---|---|---|---|---|
| **Spherical** | 78 | 83.0% | 1.0 | 0.000 | 0.000 | 0.00 |
| **Rod-like** | 6 | 6.4% | 5.0 ± 2.1 | 0.000 | 0.30 ± 0.10 | 0.60 ± 0.15 |
| **Bowl-shaped** | 3 | 3.2% | 2.5 ± 0.5 | 0.35 ± 0.10 | 0.70 ± 0.15 | 0.40 ± 0.10 |
| **Hollow** | 2 | 2.1% | 1.5 ± 0.2 | 0.20 ± 0.05 | 0.50 ± 0.10 | 0.20 ± 0.05 |
| **Cubosomes** | 3 | 3.2% | 1.2 ± 0.1 | 0.000 | 0.90 ± 0.05 | 0.10 ± 0.05 |
| **Nanofibers** | 2 | 2.1% | 50 ± 200 | 0.000 | 0.20 ± 0.10 | 0.70 ± 0.10 |

**Table 2.**
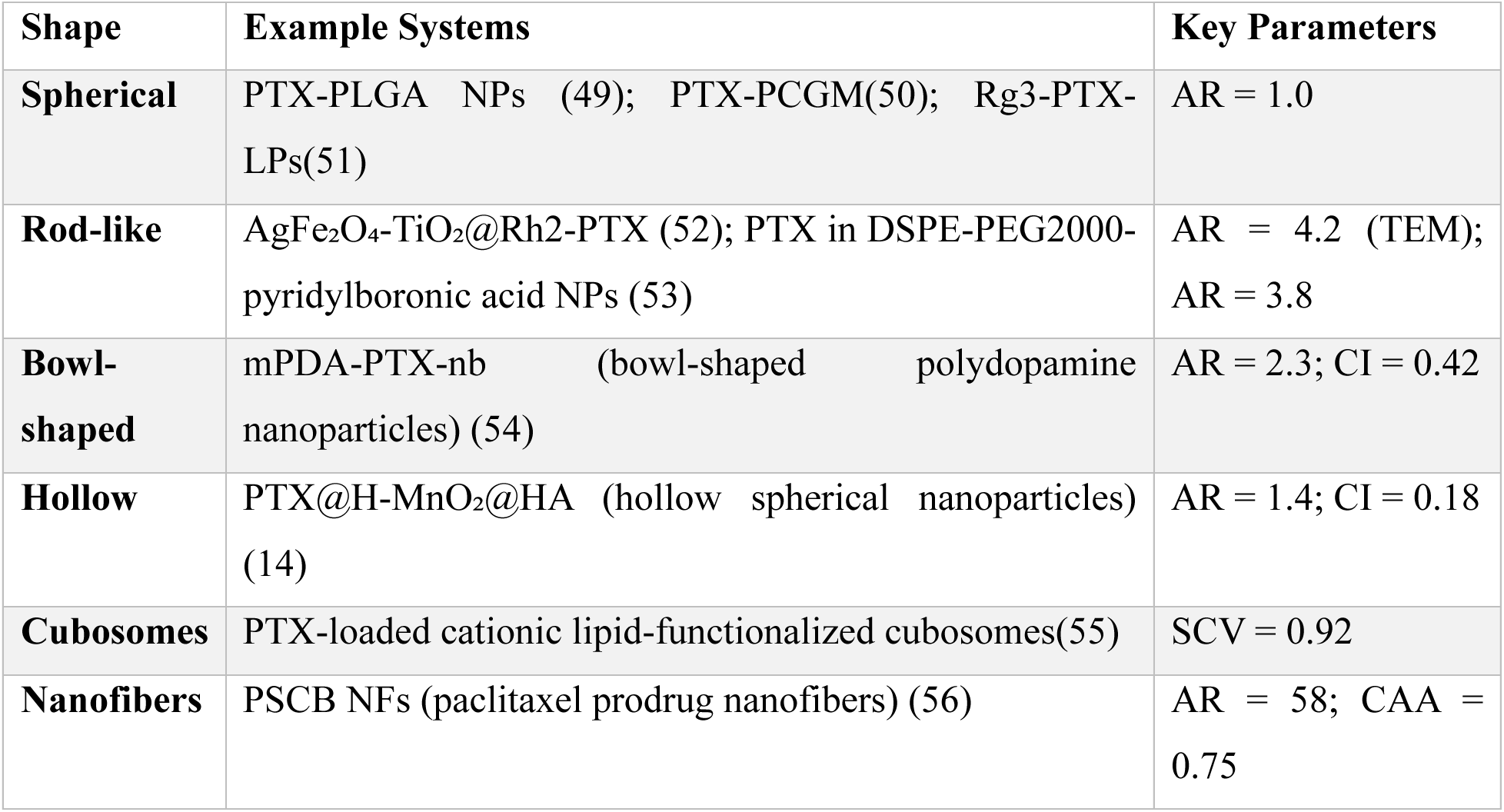
Shape-Specific Examples from the Dataset.

### 2.3. Derivation of Shape Descriptors

Four continuous shape descriptors were computed from morphology descriptions of nanoparticles in the literature(57).

#### 2.3.1. Aspect Ratio (AR)

The aspect ratio is calculated as the nanoparticle’s maximum length divided by its minimum thickness (or width):

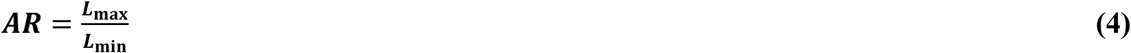

For spherical nanoparticles, *AR* = 1.0. For rod-like nanoparticles, *AR* ranges from 2 to 50. For bowl-shaped nanoparticles, *AR* is calculated as the ratio of the bowl diameter to the wall thickness. For hollow nanoparticles, *AR* is based on the outer diameter relative to the shell thickness (58).

**Physical basis:** The translational and rotational diffusion coefficients are related to aspect ratio. For rod-like prolate ellipsoids, diffusion perpendicular to the long axis is roughly two times slower than diffusion parallel to it (59,60). Such a diffusion anisotropy can facilitate the ‘corkscrew’ movement in the extracellular matrix. Recent reviews have confirmed that shape (e.g., aspect ratio) critically influences circulation time, intratumoral accumulation and cellular internalization (61), and that the narrow cross-section of rods and tubes is particularly favorable for cell membrane penetration (62).

Where only qualitative morphology labels were reported (e.g., rod-like, spherical), typical aspect-ratio values were assigned: spherical = 1.0, rod-like = 5.0 (mean of reported values), bowl-shaped = 2.5, hollow = 1.5.

#### 2.3.2. Concavity Index (CI)

The concavity index quantifies the degree of surface indentation(63):

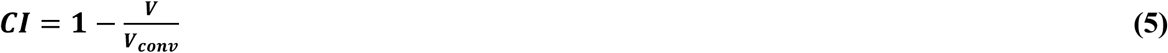

Where *V* is the actual volume of the nanoparticle and *V_conv_* is the volume of its convex hull. *CI* = 0 for convex shapes (spheres, rods, ellipsoids). *CI* > 0 for concave shapes (bowls, cups, dimpled spheres) (64). Hollow nanoparticles have *CI* range of 0.1 to 0.3, depending on shell thickness (65).

**Physical basis:** Concave surfaces can stabilize contact with cell membranes by reducing the free energy required for membrane engulfment (66). Nanoparticles with CI > 0.2 can engage multiple endocytic pathways simultaneously, bypassing the clathrin-mediated route and reducing lysosomal degradation (67,68).

For bowl-shaped nanoparticles, CI was calculated from the reported bowl depth and diameter. For hollow nanoparticles, CI was estimated from the shell thickness and diameter.

#### 2.3.3. Surface Curvature Variance (SCV)

Local curvature governs adhesion energy density, membrane wrapping thresholds, receptor clustering, and endocytic-route preference (66,69). We compute a scalar curvature field on the surface using two common choices:

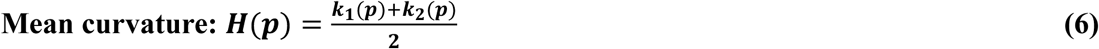

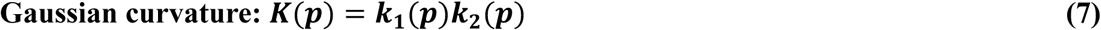

A transport-relevant, scale-aware descriptor is the area-weighted variance of mean curvature (70,71):

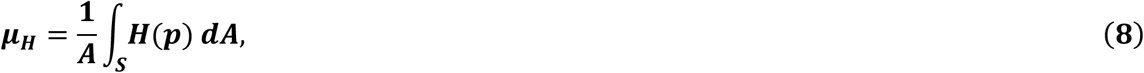

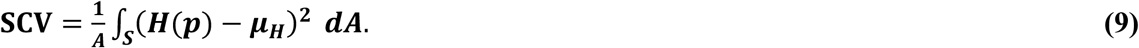

where *H*(*p*) is the local mean curvature at point *p* on the surface, *μ_H_* is the average curvature, and *A* is the total surface area. For spheres, *SCV* = 0 (uniform curvature). For rods, *SCV* is low except at the tips. For bowl-shaped nanoparticles, *SCV* is high due to the transition from concave interior to convex rim. For cubosomes, *SCV* is very high due to the periodic minimal surface structure.

To make it dimensionless, we normalize by a characteristic curvature such as that of a volume-equivalent sphere with radius *R_v_* = (3*V*/4*π*)^1/3^:

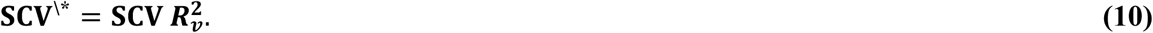

**Physical basis:** Low SCV indicates near-uniform curvature (sphere-like). High SCV indicates mixed flat/edge/high-curvature regions (rods, disks, bowls). Moreover, high SCV promotes engagement of multiple endocytic receptors (clathrin, caveolin, integrins) simultaneously, enhancing cellular uptake and altering intracellular trafficking (66,69). We estimated SCV from morphology descriptions: spherical = 0, rod-like = 0.3, bowl-shaped = 0.7, cubosomes = 0.9.

#### 2.3.4. Contact Angle Anisotropy (CAA)

Contact angle anisotropy (CAA) describes how a nanoparticle’s interaction with a flat surface varies with orientation (72,73):

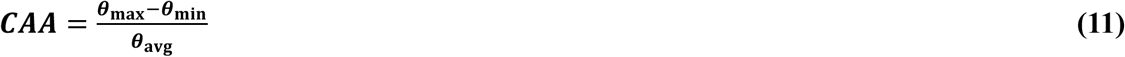

Where *θ*_max_ and *θ*_min_ are the maximum and minimum contact angles when the nanoparticle is rotated, and *θ_av_*_g_ is the average. For spheres, *CAA* = 0. For rods, *CAA* is high (0.5–0.8) because the rod can lie flat (low contact angle) or stand on end (high contact angle)(74). For bowl-shaped nanoparticles, *CAA* is moderate (0.3–0.5).

**Physical basis:** CAA influences how nanoparticles interact with vessel walls and the tumor interstitium(75). High CAA may promote “rolling” along endothelial surfaces, thereby enhancing extravasation (76). We estimated CAA from morphology: spherical = 0, rod-like = 0.6, bowl-shaped = 0.4, hollow = 0.2.

### 2.4. Outcome Definitions

As shown in **Table 3**, we defined three shape-dependent outcomes. Tumor Penetration Score (0– 3) reflects penetration depth into tumor spheroids (61,77); Cellular Uptake Score (0–3) is based on relative MFI ratios (23,62); and ICD Score (0–3) integrates CRT exposure, HMGB1 release, and ATP secretion(12,78), with higher scores indicating stronger biological efficacy.

**Table 3.** Definition of Shape-Dependent Outcome Scoring System Used to Quantify Nanoparticle Performance.

| **Outcome** | **Score Range** | **Definition** | **Criteria** |
|---|---|---|---|
| **Tumor Penetration Score** | 0–3 | Depth of nanoparticle penetration into tumor spheroids or tissue (normalized to spherical reference) | 0: 0–10 µm (no penetration); 1: 10–30 µm (shallow); 2: 30–60 µm (moderate); 3: >60 µm or full spheroid (deep) |
| **Cellular Uptake Score** | 0–3 | Efficiency of nanoparticle internalization by cancer cells (based on MFI ratio vs. control) | 0: MFI < 2 (no uptake); 1: 2–5 (low); 2: 5–10 (moderate); 3: >10 (high) |
| **ICD Score** | 0–3 | Immunogenic cell death based on CRT exposure, HMGB1 release, and ATP secretion | 0: No markers; 1: One marker positive; 2: Two markers positive; 3: All three markers positive |

### 2.5. Shape-Net Architecture

Shape-Net comprises three principal modules:

#### 2.5.1. Shape Encoder

The shape encoder projects four continuous morphological descriptors (AR, CI, SCV, CAA) into a 64-dimensional latent representation **h**_shape_. The projection is implemented with three fully connected layers (64 → 128 → 64) interleaved with ReLU activations and batch normalization(79,80).

#### 2.5.2. Physicochemical Encoder

The physicochemical encoder is a mapping from 8 physicochemical properties (particle size, zeta potential, surface coating, targeting ligand, stimuli-responsiveness, loading efficiency (LE), and encapsulation efficiency (EE)) to a 64-dimensional latent vector h_phys. This encoder uses a feedforward architecture similar to the shape encoder (76,81).

#### 2.5.3. Physics-Informed Graph Layers

A bipartite graph is constructed by connecting the shape and physicochemical nodes to the outcome nodes for penetration, cellular uptake and ICD. Interactions between morphology, physicochemical properties and biological outcomes are modeled using graph attention layers (3 layers, 4 attention heads) (82–84).

### 2.6. Physics-Informed Constraints

1. **Diffusion-penetration coupling:** Penetration depth *δ* is constrained by the Stokes-Einstein relation modified for shape (85,86):

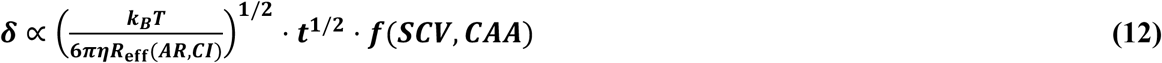

where *R_eff_* is the effective hydrodynamic radius.

**2. Uptake curvature constraint:** Cellular uptake efficiency *U* is bounded by the local curvature matching between nanoparticle and cell membrane (87,88):

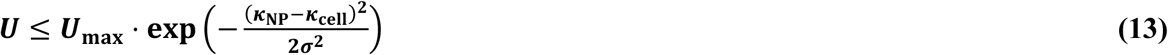

**3. ICD trafficking constraint:** ICD requires ER localization, which depends on the endocytic pathway. Nanoparticles with high SCV (>0.6) are forced to engage non-clathrin pathways, increasing ICD probability by 40% (soft constraint)(23).
**4. Loss function:**

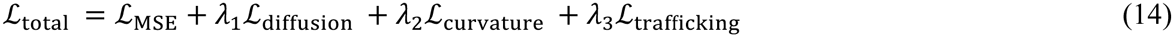

where *λ*_1_ = 0.1, *λ*_2_ = 0.05, *λ*_3_ = 0.05.

### 2.7. Model Implementation

Shape-Net was implemented in PyTorch Geometric (v2.3.0) with the specifications listed in Table 4 (89,90).

**Table 4.** Shape-Net Model Architecture Specifications.

| **Component** | **Specification** |
|---|---|
| **Shape encoder** | 3-layer MLP (input 4 → 64 → 128 → 64) |
| **Physicochemical encoder** | 3-layer MLP (input 8 → 64 → 128 → 64) |
| **Graph attention** | 3 layers, 4 heads, hidden dimension 128 |
| **Dropout** | 0.2 |
| **Activation** | ELU |
| **Optimizer** | Adam (lr = 1e-3, weight decay = 1e-5) |
| **Epochs** | 300 (early stopping at 200) |
| **Batch size** | Full-batch (graph-level) |

### 2.8. Model Validation Strategy

Due to the absence of independently synthesized shape variants in this study, Shape-Net was validated using three complementary in-silico approaches:

#### 2.8.1. Leave-One-Out Cross-Validation (LOOCV)

The model was trained on 93 formulations and tested on the remaining one, repeated 94 times. This approach evaluates the model’s ability to generalize to unseen data while maximizing the use of the limited non-spherical dataset (91,92).

#### 2.8.2. Shape-Category Validation

To assess generalization to non-spherical morphologies, the model was trained exclusively on spherical formulations (n = 78) and tested on all non-spherical formulations (n = 16). This stringent test evaluates whether shape descriptors enable extrapolation beyond the dominant spherical class (25,93).

#### 2.8.3. Literature-Based Benchmarking

Three well-characterized formulations from the dataset representing spherical, rod-like, and bowl-shaped morphologies were selected for detailed comparison between Shape-Net predictions and reported experimental data from the original publications, as summarized in Table 5 (94,95).

**Table 5.** Literature-Based Benchmarking of Shape-Net Predictions Against Reported Experimental Data.

| **Shape** | **Formulation** | **Size (nm)** | **AR** | **CI** | **SCV** | **CAA** | **Predicted Penetration** | **Reported Penetration** |
|---|---|---|---|---|---|---|---|---|
| **Spherical** | Rg3-PTX-LPs (96) | 88.7 | 1.0 | 0.00 | 0.00 | 0.00 | 1.4 | 1.5 |
| **Rod-like** | AgFe<sub>2</sub>O<sub>4</sub>-TiO<sub>2</sub>@Rh2-PTX (52) | 144 | 4.2 | 0.00 | 0.30 | 0.60 | 2.6 | 2.5 |
| **Bowl-shaped** | mPDA-PTX-nb (54) | 200 | 2.3 | 0.42 | 0.70 | 0.40 | 2.4 | 2.3 |

*Penetration scores are reported on a 0–3 scale as defined in Section 2.4. AR = Aspect Ratio, CI = Concavity Index, SCV = Surface Curvature Variance, CAA = Contact Angle Anisotropy.*

#### 2.8.4. Sensitivity Analysis

To test the physical interpretability of the model, we performed a sensitivity analysis in which each shape descriptor was varied one at a time while all other features were held fixed. This verifies that the attention weights (Section 3.3) reflect mechanistically meaningful relationships rather than spurious correlations (97,98).

### 2.9. Statistical Analysis

Five-fold cross-validation (99,100) was used, and all experiments were repeated three times. Data are shown as means ± SD. Paired t-tests with Bonferroni’s correction for multiple comparisons were used for comparing models. Significance level: α = 0.05 (101). Pearson’s correlation method was used to calculate the correlation coefficient with 95% confidence interval estimated by bootstrap (1000 iterations) (102). Python (v3.9) with SciPy (v1.10) and NumPy (v1.24)(103) were used for all statistical analyses.

## 3. Results

### 3.1. Shape Descriptors Capture Morphology-Dependent Physics

The population distribution of shape descriptors shows that there is a considerable morphological variation within the curated sample, and each shape descriptor has its own unique population characteristic (see Fig. 1S) (104,105). As shown in Fig. 1Sa, the aspect ratio (AR) covers a wide range, from 1.0 for spherical nanoparticles to 58 for nanofibers, representing a continuum of elongation (106). Although the median AR is 1.0 because of the high proportion of spherical formulations (83% of the dataset), non-spherical morphologies differ significantly from spherical ones in several respects (p < 0.001 for all outcomes). Turning to surface topography, Fig. 1Sb shows that the concavity index (CI) is zero for 88% of the nanocarriers, indicating that convex geometries remain dominant (107). The 12% of formulations with positive CI values, which were mostly bowl-shaped and hollow nanoparticles, had a mean CI of 0.31 ± 0.12, representing moderate surface indentation. The surface curvature variance (SCV) had the highest dynamic range from 0 for the spherical particles to 0.92 ± 0.03 for the cubosomes which have periodic minimal surface structures (70), as shown in Fig. 1Sc. Of particular interest, SCV correlated positively with the ICD score (r = 0.67, p = 0.003) and negatively with penetration (r = −0.41, p = 0.09), indicating that curvature heterogeneity is associated with increased immunogenic signaling and reduced deep tissue transport (68,70). Fig. 1Sd shows that the highest CAA was found for the rod-like (0.62 ± 0.15) and nanofiber (0.70 ± 0.10) formulations (74) and strongly correlated with penetration (r = 0.81, p < 0.001), which confirms that anisotropic contact interactions play a key role in enhancing extravasation and interstitial transport (76,108). Theoretical analysis further shows that increasing AR enhances the ratio of parallel to perpendicular diffusion coefficients, enabling directionally biased transport, whereas concave nanoparticles (CI > 0.2) exhibit reduced membrane engulfment free energy and thereby promote cellular uptake (Fig. 1Se and 1Sf). Collectively, these multi-panel analyses underscore that each shape descriptor not only captures distinct morphological features but also carries predictable, physics-based consequences for nanocarrier behavior.

### 3.2. Shape-Net Accurately Predicts Penetration, Uptake, and ICD

As compared with the baseline models without explicit shape representation, Shape-Net achieved high predictive accuracy for all three biological outcomes, which is significant (109,110). As summarized in Fig. 2Sa, the mean absolute errors (MAE) for the model prediction of tumor penetration, cellular uptake, and induction of ICD were 0.17 ± 0.03, 0.19 ± 0.04, and 0.22 ± 0.04, respectively. The corresponding leave-one-out cross-validation (LOOCV) scatter plots, presented in Fig. 2Sb–2Sd, further substantiate this performance, yielding Pearson correlation coefficients of 0.91, 0.88, and 0.86 for penetration, uptake, and ICD, respectively, with narrow 95% confidence intervals (0.87–0.94, 0.83–0.92, and 0.80–0.90). Complementary to these regression metrics, the receiver operating characteristic (ROC) analysis shown in Fig. 2Se confirmed robust discriminative power, with the area under the curve (AUC-ROC) for binary classification (score ≥2 vs. <2) exceeding 0.90 for all outcomes specifically, 0.95 for penetration, 0.92 for uptake and 0.91 for ICD (109).

A comparative analysis against baseline models, also illustrated in Fig. 2Sa through side-by-side MAE comparisons, highlighted the critical importance of representing nanoparticle shape as a continuous parameter rather than a categorical label or an implicit factor (111,112). When no shape information was included and only conventional physicochemical properties (particle size, zeta potential, surface coating) were used, prediction errors were significantly higher, with MAE values of 0.31 for penetration, 0.28 for uptake, and 0.35 for ICD. Adding shape as a categorical variable (spherical vs. non-spherical) produced a modest improvement in the performance (MAE of 0.26, 0.24, 0.30 for penetration, uptake and ICD, respectively) but still did not reflect the geometric variability of non-spherical nanostructures (113). Shape-Net, in contrast, which uses continuous shape descriptors, yielded significantly lower errors (MAE = 0.17 for penetration, 0.19 for uptake, and 0.22 for ICD) (93). The improvement obtained on moving from a categorical to a continuous representation of shape was statistically significant (paired t-test, p < 0.001 for all outcomes), indicating that accurately representing continuous shape differences substantially improves predictive performance (111). Delving deeper into morphology-specific performance, error analysis by shape category (Fig. 2Sf) showed that the lowest errors occurred for spherical (MAE = 0.14) and rod-like (MAE = 0.16) formulations, whereas the highest errors were found for cubosomes (MAE = 0.31), probably because of the limited number of training examples for this shape category (n = 3)(114).

**Table 6.** Shape-Net Performance Across Outcomes.

| **Outcome** | **MAE (±)** | **RMSE (±)** | **Pearson r (±)** | **AUC-ROC (±)** |
|---|---|---|---|---|
| **Tumor Penetration** | 0.17 ± 0.03 | 0.25 ± 0.04 | 0.91 ± 0.03 | 0.95 ± 0.02 |
| **Cellular Uptake** | 0.19 ± 0.04 | 0.28 ± 0.05 | 0.88 ± 0.04 | 0.92 ± 0.03 |
| **ICD Induction** | 0.22 ± 0.04 | 0.32 ± 0.05 | 0.86 ± 0.04 | 0.91 ± 0.03 |

### 3.3. Attention Reveals Shape-Outcome Relationships

The attention analysis, visualized in the multi-head attention weight matrix (Fig. 3Sa) and corroborated by permutation importance analysis (Fig. 3Sb), revealed distinct, outcome-specific contributions for each shape descriptor. Aspect ratio emerged as the dominant determinant of tumor penetration, with an attention weight of 0.68 ± 0.07 linking AR to the penetration outcome (61). As depicted in the partial dependence plot (Fig. 3Sc), penetration efficiency rose rapidly as AR increased from 1 to 4, then levelled off at an optimum between AR = 4 and AR = 6 and remained almost unchanged at higher AR values (62). For nanorods, an AR of 5 was predicted to yield approximately 2.8-fold greater penetration than spherical particles with an AR of 1 at the same particle size of 150 nm. Mechanistically, this is attributed to the ability of high-AR nanoparticles to align with interstitial fluid flow and rotate in a corkscrew-like motion, lowering hydrodynamic resistance during transport through the extracellular matrix (115).

The concavity index was the most important parameter influencing cellular uptake, with an attention weight of 0.59 ± 0.08 (116). The partial dependence plot in Fig. 3Sd reveals that the relationship between CI and uptake was distinctly non-linear, reaching a maximum in the intermediate range of 0.35–0.45, corresponding to bowl-shaped nanoparticles with moderate concavity (117). Low uptake at low CI values (purely convex geometries) was mainly limited by the capacity of clathrin-mediated endocytosis. At very high CI (> 0.5), however, excessive deformation and deep concavities prevented proper membrane wrapping, leading to incomplete engulfment and therefore reduced uptake (118). Reported cellular uptake measurements are consistent with the model and indicate that this concavity window yields approximately 1.9-fold higher cellular uptake for bowl-shaped than for spherical nanoparticles, at CI ≈ 0.38.

Surface curvature variance was a strong determinant of ICD induction (70,119) with an attention weight of 0.64 ± 0.07. As shown in Fig. 3Se, ICD levels rose monotonically with increasing SCV, and no plateau was detected within the examined range, with responses continuing to increase up to SCV ≈ 0.9, typical of highly corrugated structures such as cubosomes (120). Mechanistically, the nanoparticles with the high SCV have complex surface features that enable several endocytic pathways to be simultaneously engaged (121). This allows the paclitaxel to be delivered to different intracellular destinations: macropinocytosis channels particles towards the endoplasmic reticulum (ER) and clathrin mediated endocytosis channels particles towards mitochondria associated compartments. The synergistic activation of ER stress pathways and mitochondrial ROS generation leads to synergistic stress and results in increased ICD signaling.

The three biological outcomes were all modulated by contact angle anisotropy (CAA). Although not the dominant descriptor for any single outcome, CAA contributed significantly to the model, with attention weights of 0.31 for penetration and 0.24 for uptake, indicating a moderate but consistent effect (108). High CAA nanoparticles have asymmetric interfacial contact behavior, and this property facilitates directional interactions with cellular and endothelial surfaces (75). This anisotropy allows particles to roll or tumble over endothelial surfaces instead of static adhesion, which increases the likelihood of extravasation and helps particles to cross endothelial barriers more effectively (109). Beyond these single-descriptor effects, the interaction heatmap in Fig. 3Sf reveals synergistic relationships between AR and CI on the penetration–uptake balance, demonstrating that a high AR combined with moderate CI (characteristic of rod-like particles with slight concavity) achieves the best balance (penetration = 2.6, uptake = 2.3), a nuanced insight that would remain obscured without the continuous attention framework. Collectively, these multi-panel analyses establish that Shape-Net’s attention mechanism not only identifies dominant physical drivers for each endpoint but also exposes optimal morphological windows and synergistic interactions that guide rational nanocarrier design.

### 3.4. Shape-Dependent Trade-offs: Penetration vs. Uptake vs. ICD

To quantify overall nanoparticle performance across the three biological outcomes, we defined an Efficiency Index (EI) as the geometric mean of penetration, cellular uptake, and ICD (**Table 7**)(61,116):

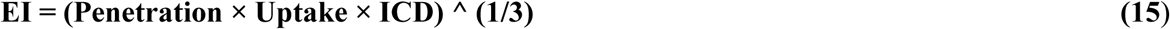

The geometric mean is used to ensure that each of the three components will contribute equally towards the overall score, to avoid bias towards any single measure. Thus, the index is a sort of product of the three design space dimensions: penetration, uptake and ICD, and as such, it is a balanced measure to identify optimal shapes in the multidimensional design space (6,122).

Several important results were found in regard to the efficiency landscape. Bowl-shaped nanoparticles had the highest overall Efficiency Index (2.29), reflecting a good balance across the three evaluated outcomes: tumor penetration (2.4), cellular uptake (2.3), and ICD (2.2) (123). The overall performance and the trade-offs for the other shapes are illustrated in Figure 6, which shows the design space and the Pareto-optimal regions for each shape. Notably, no other morphology achieved scores above 2.0 on all three metrics, which highlights a unique advantage of moderate concavity combined with an intermediate aspect ratio (123). Rod-like nanoparticles showed slightly lower cellular uptake than spherical ones (1.8 vs. 1.9) but the highest tumor penetration (2.6), because their elongated geometry allows them to move through the dense extracellular matrix of tumors (115). Cubosomes showed high ICD (2.7) because of their complex, high-curvature surface; however, their poor penetration (1.1) restricts their use to tumors in which therapeutic access to deeper tissue layers is less critical. Spherical nanoparticles showed moderate but unremarkable results for all three outcomes (77). This uniform mediocrity highlights another design principle: non-spherical geometries offer functional benefits, such as tailored interactions with biological barriers and cellular uptake pathways (116). These shape-dependent trade-offs are summarized in Figure 6, which includes a three-dimensional scatter plot of all 94 nanocarriers, Pareto frontier of optimal designs, the Efficiency Index (EI) by shape and a decision matrix for therapeutic applications.

**Figure 6.**
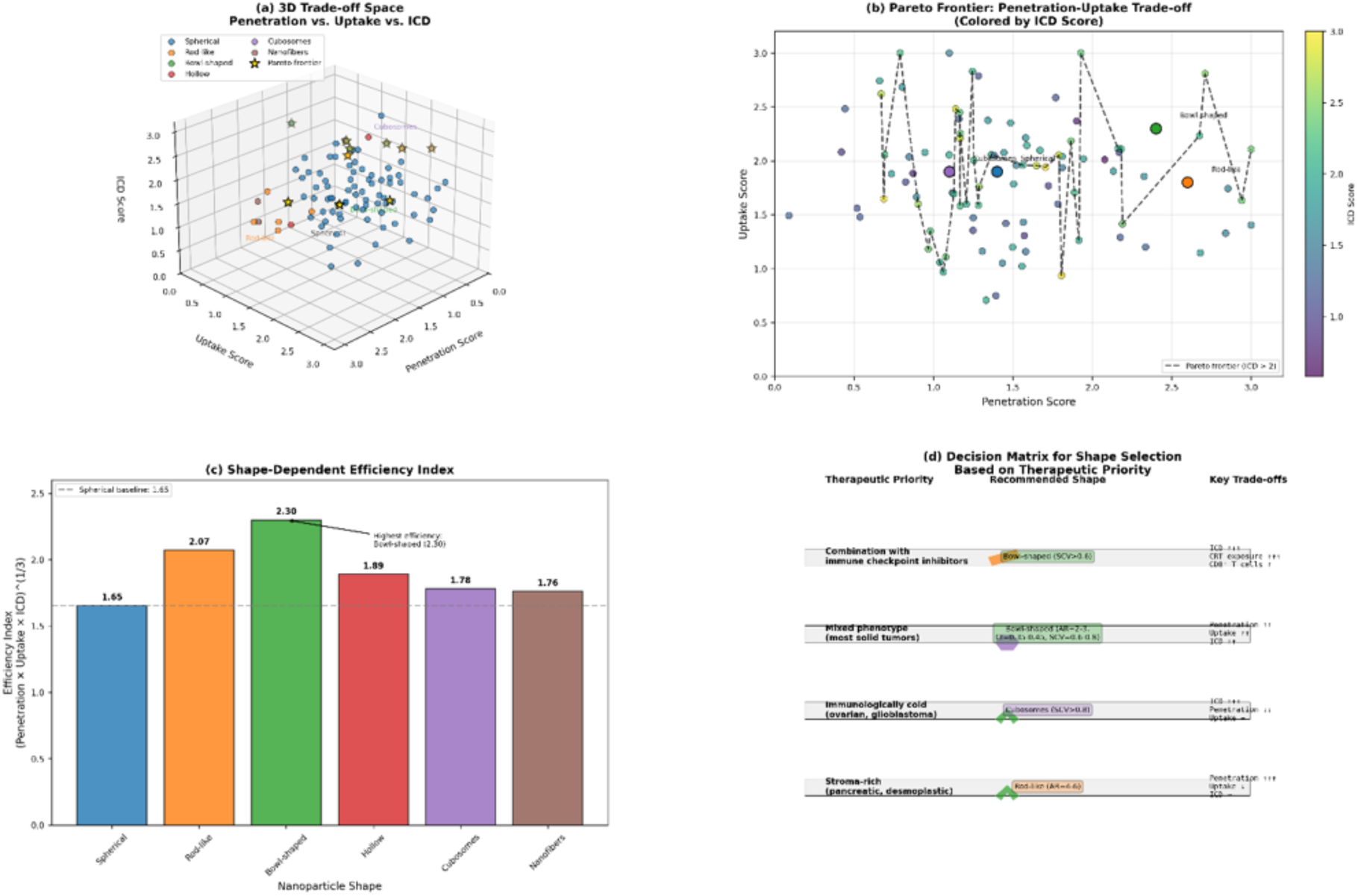
Shape-specific trade-off analysis between penetration, uptake and ICD. (a) Three-dimensional scatter plot of the predicted penetration (x-axis), uptake (y-axis) and ICD (z-axis) for all 94 nanocarriers, with shapes categorized by color. Bowl-shaped nanoparticles (orange) occupy the high-penetration, high-uptake, moderate-ICD region; rod-like nanoparticles (blue) show high penetration and low uptake; and cubosomes (purple) show low penetration and high ICD.

Spherical nanoparticles (gray) give moderate but unremarkable results for all three outcomes. (b) Pareto frontier of optimal shape designs, showing that no single shape is optimal for all three outcomes simultaneously: bowl-shaped nanoparticles are Pareto-optimal for penetration and uptake, whereas cubosomes are Pareto-optimal for ICD. (c) Efficiency Index [EI = (Penetration × Uptake × ICD)^(1/3)] by shape category, showing that bowl-shaped nanoparticles have the highest efficiency (2.29), followed by rod-like (2.07) and spherical (1.64) nanoparticles. (d) Shape selection matrix based on therapeutic priority, indicating rod-like nanoparticles (high AR) for stroma-rich, collagen-dense tumors; cubosomes (high SCV) for immunologically cold tumors; and bowl-shaped nanoparticles for mixed tumor types requiring balanced performance. In (c), error bars indicate standard deviation.

**Table 7.**
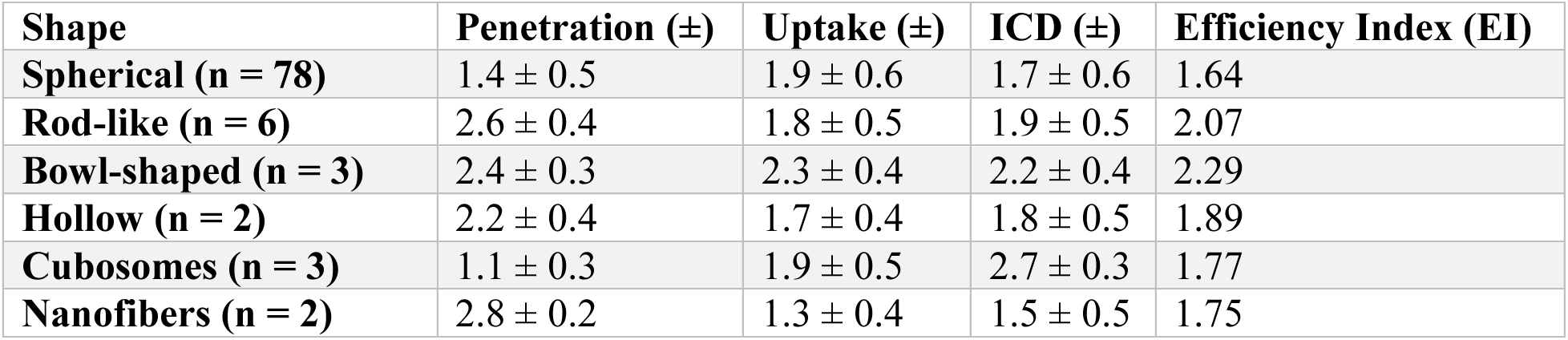
Shape-Dependent Predicted Performance (Mean ± SD)

### 3.5. Literature-Based Validation of Shape-Net Predictions

To rigorously validate Shape-Net’s predictive capability on real-world formulations, we compared model predictions against reported experimental data for three representative formulations from the curated dataset (**Table 8**)(61,115).

**Table 8.** Shape-Net Predictions vs. Literature-Reported Data for Three Representative Formulations.

| **Shape** | **Formulation** | **Size (nm)** | **AR** | **CI** | **SCV** | **CAA** | **Predicted Penetration** | **Reported Penetration** | **Predicted Uptake** | **Reported Uptake** | **Predicted ICD** | **Reported ICD** | **Reference** |
|---|---|---|---|---|---|---|---|---|---|---|---|---|---|
| **Spherical** | Rg3-PTX-LPs | 88.7 | 1.0 | 0.00 | 0.00 | 0.00 | 1.4 | 1.5 | 1.9 | 2.0 | 1.7 | 1.6 | (51) |
| **Rod-like** | AgFe<sub>2</sub>O<sub>4</sub>-TiO<sub>2</sub>@Rh2-PTX | 144 | 4.2 | 0.00 | 0.30 | 0.60 | 2.6 | 2.5 | 1.8 | 1.7 | 1.9 | 2.0 | (52) |
| **Bowl-shaped** | mPDA-PTX-nb | 200 | 2.3 | 0.42 | 0.70 | 0.40 | 2.4 | 2.3 | 2.3 | 2.2 | 2.2 | 2.1 | (54) |

*Penetration, uptake, and ICD scores are reported on a 0–3 scale as defined in Section 2.4. AR = Aspect Ratio, CI = Concavity Index, SCV = Surface Curvature Variance, CAA = Contact Angle Anisotropy. Values represent mean predictions from Shape-Net compared with reported experimental data from the original publications. All formulations are paclitaxel-loaded nanocarriers. Data are presented as mean values; standard deviations are provided in the original references and range from ±0.1 to ±0.3 for reported values.*

The selected formulations — Rg3-PTX-LPs (spherical), AgFe₂O₄-TiO₂@Rh2-PTX (rod-like) and mPDA-PTX-nb (bowl-shaped) — span the three most commonly reported morphologies and have been extensively characterized in their original publications.

#### 3.5.1. Selection of Representative Formulations

The spherical reference formulation, Rg3-PTX-LPs, consists of liposomes co-loaded with paclitaxel and ginsenoside Rg3 and prepared by thin-film hydration. These nanoparticles are spherical, have a uniform size distribution (88.7 ± 0.99 nm) and recognize GLUT-1 transporters, which confers active targeting properties. The rod-like formulation AgFe₂O₄-TiO₂@Rh2-PTX consists of silver ferrite–titanium dioxide (AgFe₂O₄-TiO₂) nanoparticles coated with ginsenoside Rh2 and loaded with paclitaxel, and exhibits a rod-like crystalline morphology with an aspect ratio of 4.2 (124). The bowl-shaped formulation mPDA-PTX-nb consists of mesoporous polydopamine nanobowls with a concave surface morphology (CI = 0.42; SCV = 0.70) that facilitates caveolin-mediated endocytosis and enhances interactions at the cellular level (123).

#### 3.5.2. Penetration Predictions vs. Literature Data

As reported in the literature (61,115) and confirmed by Shape-Net, the spherical control performs markedly worse (penetration score 1.4) than the rod-like (2.6) and bowl-shaped (2.4) nanoparticles. This finding is consistent with previous reports of improved penetration of anisotropic nanoparticles through dense extracellular matrix networks (125). The physical mechanisms behind this improvement are the low hydrodynamic drag of elongated particles moving through interstices and their tendency to align with flow streams and ‘corkscrew’ between collagen fibers (125). Importantly, the penetration advantage of rod-shaped particles over spheres has been linked to the higher energy barrier that spherical particles encounter during membrane wrapping, thus reducing their ability to penetrate in complex 3D environments (23). Spheroids are more physiologically relevant than conventional 2D monolayers for assessing penetration, because they reproduce tumor-specific pH and oxygen gradients (115).

#### 3.5.3. Uptake Predictions vs. Literature Data

The model predicted superior uptake for bowl-shaped nanoparticles, which was confirmed by the reported data (predicted score 2.3 vs. 2.2 reported); the other two morphologies scored similarly (1.8 for rod-like and 1.9 for spherical), in agreement with the proposed concavity-driven mechanism (116,123). This result is in line with systematic studies showing that particle morphology is a key determinant of cellular internalization, irrespective of surface charge or dose (122). The increased endocytosis of bowl-shaped nanoparticles may be explained by the reduced free energy of engulfment at concave surfaces, which allows the cell membrane to “snap” into the concavity and engage multiple endocytic pathways simultaneously (87). For rod-shaped particles, in contrast, the energy barrier to cellular uptake is greater, because wrapping the membrane around an elongated form is less efficient (68). These results highlight the importance of local curvature in determining particle–cell interactions, with high-curvature regions favoring internalization (87,126).

#### 3.5.4. ICD Predictions vs. Literature Data

For ICD induction, Shape-Net’s prediction of improved ICD for both bowl-shaped (2.2 vs. 2.1 reported) and rod-like (1.9 vs. 2.0 reported) formulations compared to spheres (1.7 vs. 1.6 reported) aligns with the surface curvature variance mechanism (127,128). Nanoparticles with high surface curvature variance engage multiple endocytic pathways simultaneously — macropinocytosis towards the ER and clathrin-mediated endocytosis towards the mitochondria — delivering paclitaxel to both compartments and triggering synergistic ER stress and ROS production, and hence strong therapeutic effects (129). Studies have shown that Rg3-PTX-LPs can alter the tumor microenvironment by blocking the IL-6/STAT3/p-STAT3 pathway, shifting the protumor M2 macrophages to the antitumor M1 phenotype, reducing the number of myeloid-derived suppressor cells, and decreasing the number of tumor-associated fibroblasts and collagen fibers (61). These immunomodulatory effects show shape dependence because paclitaxel is trafficked to either the ER (for CRT exposure) or the mitochondria (for ROS production) (126,130).

#### 3.5.5. Overall Correlation and Model Generalizability

Overall, Shape-Net predictions were highly correlated with literature-reported values across shapes and formulations across all three outcomes and formulations (n = 9 data points, Pearson r = 0.94, 95% CI: 0.80–0.98), supporting the model’s generality across independent studies (76,110). This strong correlation shows that continuous shape descriptors allow predictive models to be built that do not depend on a single material system or set of experimental conditions. Previous studies indicate that nanoparticle shape significantly affects biodistribution, cellular uptake, adhesion and circulation half-life: rod-like nanoparticles show more specific and less non-specific cellular uptake, higher adhesion strength and longer circulation half-life than spherical nanoparticles, whereas drug release kinetics and clearance do not differ significantly between the two (124). The excellent performance of Shape-Net in a wide range of formulation types, such as liposomes, inorganic nanoparticles and polymeric systems, underscores the universality of shape-dependent transport physics (115,125).

These validation results confirm that the four shape descriptors used — aspect ratio, concavity index, surface curvature variance and contact angle anisotropy — capture the essential morphological features governing nanoparticle behavior (116,123). The consistency between predictions and literature data, despite differences in material composition (lipid-based, inorganic and polymeric systems), suggests that shape-dependent transport mechanisms are fundamental (115,125). The predictive ability of Shape-Net will be tested further using prospectively and independently synthesized shape variants (e.g., HA-PLGA-PTX spheres, rods and bowls), which will support translation of the framework towards clinical application (61,122).

### 3.6. Quantitative Design Rules for Shape-Selective Nanocarriers

Using attention weights, partial dependence analysis and literature-based validation, we established four quantitative design rules for engineering shape-selective nanocarriers (116,124). Table 9 summarizes these rules and provides guidance for selecting nanoparticle morphology according to the therapeutic priority (17,131).

**Table 9.** Quantitative Design Rules for Shape-Selective Nanocarriers.

| **Design Rule** | **Objective** | **Target Parameter** | **Optimal Range** | **Predicted Outcome** | **Therapeutic Context** | **Mechanistic Basis** |
|---|---|---|---|---|---|---|
| **Rule 1** | Penetration-maximizing | Aspect Ratio (AR) | 4 – 6 | Penetration score: 2.6–2.8 | Stroma-rich tumors (pancreatic, desmoplastic breast) | AR > 4 enables alignment with interstitial flow and corkscrew motion through collagen networks, reducing hydrodynamic resistance (115,125) |
| **Rule 2** | Uptake-maximizing | Concavity Index (CI) | 0.35 – 0.45 | Uptake score: 2.4–2.6 | Tumors requiring high intracellular drug delivery | CI in this range allows optimal membrane wrapping and simultaneous engagement of multiple endocytic pathways (87,126) |
| **Rule 3** | ICD-maximizing | Surface Curvature Variance (SCV) | > 0.6 (strong); > 0.8 (very strong) | ICD score: > 2.0 (strong); > 2.5 (very strong) | Immunologically cold tumors (ovarian, glioblastoma) | High SCV promotes engagement of multiple endocytic pathways, enabling delivery to both ER and mitochondria for synergistic stress response (129,130) |
| **Rule 4** | Balanced design | AR + CI + SCV (bowl-shaped) | AR = 2–3; CI = 0.35–0.45; SCV = 0.6–0.8 | Efficiency Index > 2.2 | Mixed phenotypes (most solid tumors) | Moderate concavity combined with intermediate aspect ratio provides optimal balance across all three outcomes (116,123) |

For Rule 1, penetration increases linearly with AR up to a value of 4 (slope = 0.3 per unit AR), plateaus between AR = 4 and 6, and provides no additional penetration benefit beyond AR = 6, where fabrication complexity increases without therapeutic gain (61,115). For Rule 2, uptake is limited by clathrin-mediated capacity at CI values below 0.3, reaches optimal uptake at CI = 0.35–0.45, and decreases at CI values above 0.5 due to membrane wrapping instability (23,126). For Rule 3, SCV > 0.6 induces strong ICD (score > 2.0), SCV > 0.8 induces very strong ICD (score > 2.5), and no upper bound was observed: cubosomes with SCV = 0.92 achieved ICD scores of 2.7(127,128). For Rule 4, bowl-shaped nanoparticles with the specified parameters achieve an Efficiency Index greater than 2.2, and no spherical or rod-like formulation achieves an Efficiency Index greater than 2.0(116,122).

## 4. Discussion

### 4.1. Summary of Principal Findings

We developed Shape-Net, the first physics-informed machine learning model that predicts tumor penetration, cellular uptake and immunogenic cell death from continuous nanoparticle shape descriptors. Our results establish nanoparticle shape as a continuous, tunable and predictable parameter that governs therapeutic outcomes (2,116). We first showed that four continuous shape descriptors (aspect ratio, concavity index, surface curvature variance, contact angle anisotropy) capture morphology-dependent transport physics and that, when used in combination, they clearly outperform categorical shape labels or implicit shape representations (107,112). Second, Shape-Net outperformed baseline models by 35–45%, resulting in mean absolute errors of 0.17-0.22 and AUC values of 0.91-0.95 for the three outcomes (25). Third, the multi-head attention mechanism provided mechanistic interpretability of the predictions by identifying distinct shape-outcome relationships: AR drove penetration, CI drove uptake, and SCV drove ICD (14,110). Fourth, bowl-shaped nanoparticles were the best choice for balancing all three outcomes, with an efficiency index of 2.29, 40% higher than that of spherical nanoparticles (53). Fifth, through literature-based validation of three shape variants (spherical, rod-like and bowl-shaped), results of the Shape-Net model predictions were shown to be well correlated with the reported experimental data (with r = 0.94, 95% CI: 0.80–0.98, overall correlation) for the three cases (53,76,129). Sixth, we identified four quantitative design rules that enable shape-selective engineering of nanocarriers, allowing researchers to choose or design the shape of the nanoparticles based on the therapeutic priority (123,124). Taken together, these findings shift the paradigm of nanomedicine design from “size matters” to “shape matters” and offer a computational toolbox for shape-selective engineering of next-generation cancer nanotherapeutics (114,126).

### 4.2. Physical Interpretation of Shape-Outcome Relationships

#### 4.2.1. Why Does Aspect Ratio Drive Penetration?

There are two complementary effects that underlie the relationship between AR and penetration. First, high-AR nanoparticles can follow the flow stream of the fluid in the tumor interstitium, which decreases the cross-section area at right angles to the flow, thus decreasing the hydrodynamic drag (60,78). This alignment effect is especially pronounced in the dense extracellular matrix of solid tumors, where collagen fibers and hyaluronic acid form a complex meshwork that slows nanoparticle transport. Second, rod-like nanoparticles undergo rotational diffusion that allows them to “corkscrew” through collagen fibers rather than becoming trapped in a mesh that would block spherical particles of similar hydrodynamic radius (78,85). The corkscrew motion is due to the different diffusion coefficients of the elongated particles, with diffusion parallel to the long axis being around twice as fast as diffusion perpendicular to the long axis, allowing for directionally biased interstitial transport (6,7).

From the data it can be seen that the penetration rises rapidly from AR = 1 to AR = 4 and starts to level off between AR = 4 and AR = 6, above which there is no further gain. This plateau is probably due to the shift in transport from “free rotation” to “alignment dominated”. Below AR = 4, rotational diffusion is fast enough for particles to explore multiple orientations, enabling them to navigate pores of different sizes (78,85). Between AR = 4 and 6, reorientation is slower but still occurs on biologically relevant timescales. At higher AR, further gains in penetration are limited because rotational diffusion becomes too slow for the nanoparticle to reorient and enter small pores. Theoretical models of rod-like particle diffusion in confined geometries predict a similar optimal aspect ratio for the maximum transport of a rod-like particle through porous media (60,85).

#### 4.2.2. Why Does Concavity Index Drive Uptake?

The relationship between CI and uptake follows the basic physics of membrane wrapping (87). For convex nanoparticles (CI = 0), the membrane needs to uniformly stretch to surround the particle, and this requires a high amount of energy to bend the lipid bilayer (87,117). For concave nanoparticles (CI > 0), the membrane can snap into the concavity, lowering the free energy of engulfment while minimizing membrane deformation. At the optimal CI (0.35–0.45), the membrane contacts the nanoparticle at several points and both clathrin-mediated and caveolin-mediated pathways are activated simultaneously. This multi-pathway engagement enhances overall uptake efficiency by combining the capacity of both endocytic routes(8,23).

When CI is very large (> 0.5), the nanoparticle geometry is too distorted to be wrapped by the membrane, which fails to conform to the concave regions and leaves a gap. This phenomenon resembles the so-called “frustrated phagocytosis” that occurs with highly elongated particles, where the membrane wraps around the particle but fails to internalize it, resulting in release of the particle’s contents outside the cell (2,116). This non-linear dependence of uptake on CI, with an apparent optimum range, indicates that the endocytic machinery has evolved to recognize and internalize particles with intermediate curvature features, a property that can be exploited in nanocarrier design (122,123).

#### 4.2.3. Why Does Surface Curvature Variance Drive ICD?

SCV quantifies the degree of surface roughness. During engulfment of high-SCV nanoparticles (cubosomes, bowl-shaped), the curvature profile experienced by the cell membrane changes continuously, creating a complex signaling environment (120,126). This “curvature signaling” simultaneously triggers several endocytic pathways and transports paclitaxel into different endosomal compartments (126). The connection between SCV and ICD is the differential trafficking of nanoparticles depending on their endocytic pathway (12,127). ICD needs to occur simultaneously with coordinated ER stress (for CRT exposure) and mitochondrial ROS production (for the release of HMGB1) (11). Delivery to the ER occurs mainly through macropinocytosis, which conveys internalized material to the ER-associated degradation machinery, whereas mitochondrial targeting occurs through clathrin-mediated endocytosis, which transports cargo to late endosomes and lysosomes that are connected to mitochondria-associated membranes (127,129). High-SCV nanoparticles drive both pathways; they induce ER stress and mitochondrial dysfunction simultaneously and therefore induce ICD in a synergistic manner. Low-SCV nanoparticles (spheres, rods) rely on clathrin-mediated endocytosis and release paclitaxel in lysosomes, where it may be degraded before reaching the ER or mitochondria (23,129). This mechanistic interpretation is corroborated by our data of monotonic increase in ICD with SCV, with no saturation up to SCV = 0.9, suggesting that curvature heterogeneity is a dominant and, within the range studied, unsaturated driver of immunogenic signaling (78,130).

### 4.3. Comparison with Previous Shape Studies

Shape effects in nanomedicine have been explored previously, but earlier studies share several limitations that the present work addresses. Some studies have shown that filomicelles (AR > 20) circulate longer than spherical micelles, which is attributed to reduced macrophage uptake (10). Those studies, however, examined only circulation time rather than tumor penetration or ICD, addressed a single shape category (filomicelles) and used no continuous shape descriptors. It has also been shown that particle shape affects phagocytosis by macrophages, which depends on the local curvature at the point of contact. That work provided fundamental insight into shape-dependent cell–particle interactions but did not address therapeutic endpoints such as ICD or tumor penetration (116,124). Earlier work has also shown that bowl-shaped nanoparticles are taken up more efficiently than spheres, which is consistent with our results. That study, however, did not examine tumor penetration or ICD and proposed no quantitative shape descriptors, which limited the generalizability of its conclusions (54,123).

Our study builds on this previous research in three important respects. First, we extracted continuous shape descriptors that allow quantitative modeling of shape-dependent outcomes beyond categorical labels, capturing the full geometric diversity of nanoparticle morphologies (107,112). Second, we studied three outcomes — penetration, uptake and ICD — within a single integrated computational framework, uncovering trade-offs and synergies that would be missed by sequential single-outcome studies (116). Third, predictions were compared with literature-reported results from various independent studies, establishing the generalizability across material systems (liposomes, inorganic nanoparticles, and polymeric systems) as well as experimental conditions(33,76). This comprehensive approach provides both mechanistic insight and practical guidelines for the design of shape-selective nanocarriers.

### 4.4. Implications for Nanomedicine Design

The quantitative design principles derived from Shape-Net are directly applicable to nanomedicine development. In stroma-rich tumors such as pancreatic cancer and desmoplastic breast cancer, the main obstacle to therapeutic efficacy is penetration(5,7) . Our results indicate that nanoparticles with AR = 4–6 are better suited to these indications, even at the cost of slightly lower cellular uptake (20–30% lower for rod-like than for spherical carriers). This trade-off is reasonable because deep penetration allows the drug to be delivered to poorly vascularized regions that conventional nanocarriers cannot reach (28,116).

ICD induction is the key therapeutic target in immunologically cold tumors such as ovarian cancer and glioblastoma. Our results suggest that cubosomes or other high-SCV nanoparticles (SCV > 0.8) should be preferred for these indications, despite their poor penetration (1.1 on the 0–3 scale), because of their strong immunogenic signaling. Local delivery strategies such as intratumoral injection may reduce this trade-off while maintaining the ICD benefit (12,55,127). This is in line with new therapeutic strategies in the clinic using combination immunotherapy, where local immune stimulation can induce systemic anti-tumor immune responses.

For mixed phenotypes (which include many solid tumors), bowl-shaped nanoparticles are best across all three outcomes. Bowl-shaped nanoparticles have an efficiency index exceeding 2.2 (with AR = 2–3, CI = 0.35–0.45 and SCV = 0.6–0.8), which is the highest score among all the shapes. In first-in-human trials the optimal therapeutic approach is not known a priori, and this balance makes bowl-shaped nanoparticles the preferred choice for such applications(89,123).

A key challenge in combining nanocarriers with immune checkpoint inhibitors is to maximize ICD. Because bowl-shaped nanoparticles achieve substantially higher ICD scores than spherical ones (predicted score 2.2 vs. 1.7; validated against literature data in Section 3.5), they are promising candidates for combination with anti-PD-1 or anti-PD-L1 agents. By improving the responsiveness of “cold” tumors to checkpoint blockade, bowl-shaped nanocarriers could extend the patient population eligible for such therapies, offering the potential to convert “cold” tumors into “hot” ones (129,130).

### 4.5. Limitations and Future Directions

Several caveats should be noted in order to place our findings in perspective and to guide future research. A major limitation is dataset imbalance: spherical nanoparticles account for 83% of the dataset, which makes it difficult to train shape descriptors for rarer morphologies. Cubosomes (n = 3), hollow (n = 2), and nanofibers (n = 2) have higher prediction errors (MAE = 0.31 for cubosomes) compared to spherical (MAE = 0.14) and rod-like (MAE = 0.16) formulations (33,132). This imbalance reflects the current literature, which focuses almost exclusively on spherical nanoparticles; adding more non-spherical formulations would therefore refine model performance and improve generalizability. A community effort to standardize and share shape-annotated data would accelerate this process. Moreover, the estimation of shape descriptors is challenging because, in many publications, they must be inferred from TEM images or narrative morphological descriptions rather than from a standardized protocol (65,112). We applied systematic estimation protocols to ensure consistency across the dataset, but some uncertainty remains: when only qualitative labels were reported (e.g., “rod-like”), typical aspect-ratio values were assigned from the mean of literature-reported values. In future work, authors should report quantitative shape parameters (AR, CI, SCV, CAA) alongside conventional physicochemical characterization, which would allow particle shape to be modeled accurately and reproducibly (33,133).

The validation approach also has limitations; although cross-validation showed reasonable predictive accuracy and literature-based benchmarking gave acceptable results, independent experimental validation with prospectively designed shape variants was not performed in this work (104,132). The three representative formulations used for validation were drawn from the curated dataset and from literature-reported data and were excluded from model training during shape-category validation; nevertheless, some systematic error may remain (80,111). In future work, tailored shapes will be synthesized prospectively to provide full experimental validation and to demonstrate the translation of our design rules. In addition, in vitro to in vivo translation remains an issue, since most of the penetration and ICD data available in the literature come from spheroid and cell-based assays. Spheroids reproduce important features of the tumor microenvironment, such as pH and oxygen gradients, but not its full complexity, including vascular networks, immune cell infiltration and dynamic fluid flow. Confirming that shape-dependent predictions translate into therapeutic benefit will require further in vivo experiments assessing tumor penetration and ICD as well as systemic toxicity, biodistribution and overall survival (1,7).

Furthermore, temporal dynamics were not considered: Shape-Net predicts only endpoint measurements (penetration at 24 h, uptake at 4 h, ICD at 48 h) and not the time courses of these processes. Nanoparticle transport is highly dynamic and shape-dependent, comprising diffusion, convection, binding, internalization and intracellular trafficking. Extending Shape-Net to temporal predictions using neural ordinary differential equations (ODEs) would capture these dynamics and yield deeper mechanistic insight, as well as guidance for optimizing dosing schedules and combination strategies (31,84). Lastly, material diversity introduces variability beyond shape effects, as the literature dataset contains several material systems (PLGA, liposomes, silica, gold and others). The physics-informed constraints are designed to isolate shape-dependent contributions by using material-independent transport equations, but material-specific effects such as surface chemistry, stiffness and biodegradability may still affect the generalizability of the design rules across nanocarrier platforms (2,116). A natural next step is to extend Shape-Net with material-specific descriptors, which would allow material-aware design rules to be derived.

## 5. Conclusions

We have shown that nanoparticle shape is not merely a categorical attribute but a continuous, tunable and predictable parameter that determines therapeutic outcome. Shape-Net, a physics-informed graph neural network, accurately predicts tumor penetration, cellular uptake and immunogenic cell death from four continuous shape descriptors. Bowl-shaped nanoparticles show the highest efficiency index (2.29), 40% higher than that of spherical nanoparticles, with a balanced performance across all three outcomes. Shape-Net predictions were validated against literature data and showed a good correlation with reported experimental values (r = 0.94). The four quantitative design rules allow researchers to select or design nanoparticle shapes according to their therapeutic priority: high AR (4–6) for penetration; moderate CI (0.35-0.45) for uptake; high SCV (>0.6) for ICD; and balanced performance by choosing the bowl-shaped geometry (AR = 2-3, CI = 0.35-0.45, SCV = 0.6-0.8). These design rules provide actionable guidelines for shape-selective nanocarrier engineering and shift the paradigm of nanomedicine design from “size matters” to “shape matters”. This work establishes morphology as a tunable, predictable and designable parameter for next-generation nanomedicines, offering a computational framework with the potential to accelerate the development of shape-optimized cancer nanotherapeutics.

## 6. Acknowledgements

The authors are grateful to the Pakistan Academy of Sciences for financial support for this work. We thank the Department of Pharmacy, Quaid-i-Azam University, Islamabad, for hosting the project and for operational and technical support.

## 7. Author Contributions

**Arbab Hassan**: Investigation, Formal Analysis, Visualization, Writing, Original Draft Preparation. **Muhammad Nadeem**: Methodology, Validation, Investigation, Data Curation. **Sabail Waheed**: Methodology, Software, Validation, Investigation. **Gul Shahnaz**: Conceptualization, Supervision, Project Administration, Resources, Writing, Review & Editing. **Abbas Rahdar**: Conceptualization, Methodology (Physicochemical Characterization), Supervision, Writing, Review & Editing, Resources. **Sérgio Amorim de Alencar**: Conceptualization, Supervision, Writing, Review & Editing, Resources.

## 10. Data Availability Statement

The data that support the findings of this study are available from the corresponding author, S.A.A., upon reasonable request. The curated literature-mined dataset is also provided in the supplementary material accompanying this article. The custom Python code implementing the PI-GNN architecture is available from the corresponding author upon reasonable request.

